# Regional biogeography constrains habitat-associated bacterial communities across tropical coastal ecosystems

**DOI:** 10.64898/2026.11.30.768587

**Authors:** Talia Backman, Ying Giat Seah, Jen Nie Lee, Geoffrey Zahn, Benjamin J Wainwright

**Affiliations:** Applied Science Department, William & Mary, 540 Landrum Drive, Williamsburg, VA, 23185, USA; Faculty of Fisheries and Food Science, Universiti Malaysia Terengganu, Terengganu, Malaysia; South China Sea Repository and Reference Centre, Institute of Oceanography and Environment, Universiti Malaysia Terengganu, Terengganu, Malaysia; Faculty of Science and Marine Environment, Universiti Malaysia Terengganu, Kuala Nerus 21030, Malaysia; Department of Biological Sciences, National University of Singapore, 16 Science Drive 4, Singapore, 117558, Singapore

**Keywords:** marine microbiome, microbial biogeography, ocean connectivity, mangrove, coral reef, seagrass

## Abstract

Marine microbial communities are shaped by ecological processes operating across spatial scales, yet the relative influence of local habitat filtering and broader regional biogeographic processes remains poorly resolved. We tested whether bacterial community turnover was structured primarily by local habitat identity or broader regional biogeography by comparing communities across coral reef, mangrove, and seagrass habitats on the east and west coasts of Peninsular Malaysia using full-length 16S rRNA gene sequencing. Microbial alpha diversity was largely conserved across habitats and coastlines, whereas community composition varied significantly with both habitat and coast identity. Coast identity explained a significant proportion of community variation, while habitat-associated structure was also evident but was less consistently supported after accounting for site-level replication. Communities from different habitats on the same coast were more similar than communities from the same habitat on opposite coasts. This regional differentiation corresponded with broad environmental gradients between coastlines and increased with geographic separation. Ocean-connected distance explained microbial turnover more effectively than straight-line geographic distance, further highlighting the importance of marine connectivity in structuring coastal communities. Habitat-associated bacterial taxa nevertheless showed distinct patterns across coral, mangrove, and seagrass environments, indicating that habitat-associated taxonomic differences remained detectable within these broader regional patterns. Together, our findings reveal a hierarchical structure in tropical coastal microbiomes, in which habitat-associated differences are embedded within regional microbial assemblages associated with environmental gradients, geographic separation, and marine connectivity.

**Originality-Significance Statement:** This study demonstrates that regional biogeography can constrain habitat-associated bacterial communities across tropical coastal ecosystems. Using full-length 16S rRNA sequencing across coral, mangrove, and seagrass habitats on both coasts of Peninsular Malaysia, we show that coastline identity is a stronger and more consistently supported correlate of community composition than habitat identity, while habitat-associated taxonomic differences persist within regional assemblages. By integrating site-level replication, ocean-connected distance, and broad-scale environmental gradients, this study links microbial community turnover to the spatial and environmental structure of coastal ecosystems and highlights marine connectivity as an important dimension of microbial biogeography.

## Introduction

Marine microorganisms contribute to nutrient cycling, primary productivity, organic matter turnover, and other biogeochemical processes across coastal ecosystems^1–3^. Understanding the processes that structure these communities is increasingly important for predicting ecosystem responses to environmental change.

Microbial community composition reflects ecological processes operating across spatial scales, from local habitat conditions to broader regional environmental gradients and dispersal processes. At local scales, habitat filtering can select for taxa adapted to specific habitat conditions or hosts, generating distinct microbial assemblages among ecosystems such as coral reefs, mangrove forests, and seagrass meadows. These habitats differ considerably in terms of nutrient availability, organic matter inputs, oxygen dynamics, light environments, and host-associated biological interactions^4–6^, all of which can influence microbial community structure. Previous studies have shown habitat-specific microbial signatures across many marine ecosystems^7–10^, suggesting that local environmental conditions and host selection often play an important role in determining community composition.

At broader spatial scales, regional environmental conditions and dispersal pathways can structure bacterial communities across geographically separated coastal regions. Environmental gradients in temperature, salinity, nutrients, and productivity can differ among coastlines and shape microbial communities independent of local habitat identity. If regional biogeographic context strongly constrains coastal bacterial communities, then communities from different habitats on the same coast may be more similar than communities from the same habitat on opposite coasts. In addition, oceanographic connectivity can influence the movement of microorganisms between sites, potentially generating distance-decay relationships in which community similarity declines with increasing geographic or oceanographic separation. While microorganisms have high dispersal potentials, growing evidence indicates that dispersal limitation and regional environmental variation can contribute to large-scale patterns of marine microbial turnover^9,11–13^. For coastal microorganisms, oceanographic connectivity may therefore better represent spatial separation than straight-line geographic distance.

Peninsular Malaysia provides a useful setting for testing alternative explanations for microbial community structure because similar coastal habitats occur on both sides of a major landmass separating distinct marine regions. The west coast borders the Strait of Malacca, whereas the east coast faces the South China Sea. These coastlines differ in oceanographic conditions and terrestrial influences, yet both regions still support coral reef, mangrove, and seagrass habitats^14,15^. This provides an opportunity to compare the relative influence of local habitat identity and broader regional biogeographic structure.

Bacterial communities across Peninsular Malaysia may be structured by both local habitat filtering and broader regional biogeography, but the relative influence of these processes remains unclear. If habitat filtering predominates, similar habitats should support similar bacterial communities regardless of geographic region. Alternatively, if regional biogeography exerts a stronger influence, communities from different habitats on the same coastline may be more similar than communities occupying the same habitat on opposite coastlines, consistent with habitat-associated communities being assembled from regionally distinct bacterial assemblages. We tested these predictions by characterizing full-length 16S rRNA gene variation in seawater communities near coral reefs, mangroves, and seagrass meadows on both sides of the Malaysian peninsula. We predicted that (i) the relative strength of habitat and coastline effects would distinguish habitat-filtering from regional-biogeographic structuring, (ii) ocean-connected distances would explain microbial turnover better than straight-line distances, and (iii) major axes of community turnover would align with broad-scale environmental data.

## Experimental Procedures

### Sample collection, DNA extraction, library preparation and sequencing

We sampled habitat-associated seawater bacterial communities across coral reef, mangrove, and seagrass habitats on both the east and west coasts of Peninsular Malaysia. These coastlines border distinct marine regions, with the west coast opening into the Strait of Malacca and the east coast facing the South China Sea, allowing us to compare similar coastal habitats across contrasting regional oceanographic contexts. In total, we collected 110 seawater samples, including 50 from the east coast and 60 from the west coast, with 35 coral, 55 mangrove, and 20 seagrass samples overall (Table 1). At each site, replicate seawater samples were collected at high tide from waters associated with the target habitat. This design enabled us to evaluate how bacterial community structure varied with habitat identity, regional coastline, ocean-connected distance, and protected-area status. Because protected-area status was unevenly distributed across the design, with 25 samples from protected areas and 85 from unprotected areas, we treated protected-area effects as exploratory covariates rather than as a fully crossed experimental factor (Table 1).

**Table 1.** Distribution of environmental samples across habitat, coast, and protected-area status. Original n represents the number of seawater samples collected before sequencing-depth exclusions. Retained n represents samples remaining after quality filtering and exclusion of samples below the minimum sequencing-depth threshold (500 reads). Counts of retained samples are shown by habitat, coast, and protected-area status.

| **Coast** | **Habitat** | **Protected** | **Unprotected** | **Original n** | **Retained n** |
|---|---|---|---|---|---|
| East | Coral | 3 | 3 | 20 | 6 |
| East | Mangrove | 3 | 10 | 20 | 13 |
| East | Seagrass | 1 | 5 | 10 | 6 |
| West | Coral | 5 | 5 | 15 | 10 |
| West | Mangrove | 0 | 31 | 35 | 31 |
| West | Seagrass | 0 | 8 | 10 | 8 |

At each sampling site (Fig. 2A), five litres of water was passed through a 0.45 µm PES self-preserving filter (Smith-Root, Vancouver, WA, USA) via a vampire pump (Burkle, Germany). Samples were collected from the waters of mangrove forests, seagrass meadows and coral reef habitats at high tide. All samples were collected between April and June 2025.

DNA was extracted using a Qiagen Blood & Tissue Kit (Qiagen, Germantown, MD, USA), with modifications to ensure complete filter submergence during digestion. Filters were incubated overnight at 56°C in 540 μL Buffer ATL and 60 μL Proteinase K, followed by addition of 600 μL Buffer AL and 600 μL 100% ethanol. Lysate was passed through spin columns in 600 μL aliquots, subsequent wash steps followed the manufacturer’s instructions, and DNA was eluted in 100 μL Buffer AE. PCR amplification, library preparation, and sequencing were performed by Macrogen (Singapore) using PacBio Kinnex protocols for full-length 16S rRNA gene sequencing on the Revio platform. Bacterial 16S rRNA genes were amplified using primers 27F (5′-AGRGTTYGATYMTGGCTCAG-3′) and 1541R

(5′-RGYTACCTTGTTACGACTT-3′), generating an approximately 1,500 bp amplicon spanning the V1-V9 regions of the bacterial 16S rRNA gene^16^. The analytical framework underlying PacBio HiFi full-length 16S sequencing has previously been validated for accurate ASV inference and near-zero residual sequencing error^17^. Negative controls, including field blanks, extraction blanks, and PCR blanks, were included throughout sampling and library preparation to assess potential contamination.

### 16S rRNA gene processing and quality control

All analyses were conducted in R v4.4.3. PacBio HiFi full-length 16S rRNA gene sequences were processed using DADA2^18^ with quality control parameters adapted for PacBio HiFi full-length amplicons^17^. Raw per-sample FASTQs were first filtered to remove reads containing ambiguous bases (maxN = 0), followed by primer removal using cutadapt with the universal full-length bacterial primers 27F and 1541R. Quality filtering was then performed using filterAndTrim with conservative quality thresholds (maxEE = 4, truncQ = 20) and length bounds (minLen = 1200 bp, maxLen = 1700 bp) to retain full-length 16S amplicons prior to dereplication and ASV inference.

Error models were trained on a subset of filtered reads, and amplicon sequence variants (ASVs) were inferred independently for each sample. Following sequence-table construction and reapplication of length thresholds, chimeras, chloroplast and mitochondrial sequences, and phylum-unassigned taxa were removed. Taxonomic assignment was performed against the SILVA v138.2 reference database using a minimum bootstrap support threshold of 50 (minBoot = 50), allowing taxonomic classification at supported ranks while retaining ASVs that could not be confidently resolved at finer taxonomic levels. After quality filtering, chimera removal, and taxonomic cleaning, the initial dataset contained 107 environmental samples and 1,795 ASVs. Three environmental samples contained zero retained bacterial reads after quality control and taxonomic filtering and were excluded from downstream analyses (Table S1). An additional 33 samples with fewer than 500 retained bacterial reads were excluded due to insufficient sequencing depth, resulting in a final dataset of 74 environmental samples (Table S1). Rarefaction curves confirmed that retained samples generally approached asymptotic richness across both coasts, indicating adequate community sampling (Fig. S1B). Negative controls were removed prior to downstream ecological analyses; no bacterial reads were retained from negative controls following quality control and taxonomic filtering. To account for differences in sequencing depth and the compositional nature of amplicon data, ASV counts were converted to relative abundances for abundance-based analyses. Other downstream analyses used raw counts, presence-absence transformations, or distance-based approaches as specified.

### Alpha diversity analyses

Alpha diversity metrics were calculated using the cleaned phyloseq object^19^. Observed ASV richness and Shannon diversity were compared across habitat type (mangrove, coral, seagrass) and geographic region (east and west coasts). Linear mixed models were used to evaluate fixed effects of habitat, geographic region, and their interaction while accounting for site identity as a random effect. Significance testing was performed using Type III ANOVA.

### Beta diversity and community composition analyses

Beta diversity analyses were performed using phyloseq and vegan^19,20^. A phylogenetic tree constructed from aligned ASV sequences was incorporated into the phyloseq object, and unweighted UniFrac distance was used as the primary phylogenetic beta-diversity metric to quantify differences in bacterial community membership. Weighted UniFrac was additionally evaluated in spatial distance-decay analyses to assess whether spatial patterns were consistent when relative abundance was incorporated. Ordinations were generated using non-metric multidimensional scaling (NMDS), and environmental fitting analyses (envfit) were used to project latitude and longitude onto ordination space. PERMANOVA analyses were performed using adonis2() in vegan with 999 permutations. Sample-level models included log-transformed sequencing depth as a covariate. Overall-model tests evaluated the combined explanatory contributions of sequencing depth and the ecological predictors included in each model. Site-level analyses were additionally conducted using Bray-Curtis dissimilarities calculated from site-averaged relative-abundance profiles, with sampling sites treated as the units of replication. Single-factor models evaluated site, habitat, east-west coast, and protected-area effects separately, followed by additive and coast x habitat interaction models with and without protected-area status. Because protected-area status was unevenly distributed across habitats and coastlines and was associated with site identity, protected-area analyses were treated as exploratory. These analyses cannot independently distinguish protected-area status from other site-specific environmental or geographic differences. Because replicate samples within sites are not independent observations for predictors constant within sites (habitat and coast identity), we additionally performed PERMANOVA at the site level by averaging community profiles across replicates within each site, treating sites as the unit of replication (n = 19 sites). Sample-level results are reported alongside site-level results as a sensitivity check. Homogeneity of multivariate dispersion was assessed using betadisper.

To evaluate whether seagrass communities were compositionally intermediate between mangrove and coral communities, we compared habitat centroids in unweighted UniFrac principal-coordinate space. Pairwise distances among coral, mangrove, and seagrass centroids were calculated, and seagrass was considered compositionally intermediate when its distance to both coral and mangrove centroids was smaller than the distance between coral and mangrove centroids. We additionally decomposed presence-absence Sørensen dissimilarity into turnover and nestedness components using betapart. Pairwise habitat comparisons were summarized descriptively, and habitat effects on total Sørensen dissimilarity, turnover, and nestedness were evaluated using PERMANOVA with sampling sites treated as the independent units of replication. To further characterize taxonomic overlap among habitats, we defined within-study habitat core ASVs as taxa occurring in at least 50% of samples within a habitat and quantified overlap among coral, mangrove, and seagrass cores.

### Spatial analyses and ocean-distance modeling

To quantify spatial separation while accounting for coastline geometry, we calculated pairwise ocean-connected (least-cost) distances using gdistance^21^. For each pair of sampling sites, ocean-connected distance was calculated as the shortest traversable path through a rasterized marine domain, rather than allowing a straight-line path to cross land. Land polygons were buffered inward by 4 km to accommodate nearshore sampling locations, and distances were calculated using a 1-km raster in a Web Mercator projection. Sampling coordinates falling outside traversable cells were snapped to the nearest available marine cell. These distances approximate geographic connectivity through marine pathways but do not incorporate ocean currents or directly measure microbial dispersal. Ocean-connected distances were subsequently incorporated into multiple complementary analyses, including Mantel tests and multiple regression on distance matrices (MRM), to evaluate relationships between microbial community turnover and marine connectivity. Mantel tests were used to assess correlations between pairwise microbial community dissimilarity and ocean-connected distance across all samples and within individual habitat types, whereas MRM analyses were conducted as described below.

### Differential abundance analyses

Differential abundance testing was performed on raw ASV counts using corncob beta-binomial models^22^ with Wald tests to identify bacterial taxa associated with habitat and east-west coast identity. ASVs were agglomerated at the genus level, and genera present in fewer than 5% of samples were removed prior to modeling to reduce the influence of highly sparse taxa, which can decrease the stability and interpretability of differential abundance analyses in microbiome datasets^23^. Separate corncob models were fit for habitat, east-west coast identity, and a combined additive model including both variables. Significant taxa were summarized by mean relative abundance and prevalence across habitats and regions. Because replicate samples were nested within sampling sites, we additionally repeated these analyses at the site level by aggregating genus-level counts within each of the 19 sampling sites and repeating the habitat, coast, and combined corncob models. This sensitivity analysis was used to assess the robustness of taxon-level associations to the unit of replication. Differentially abundant genera were also compared with a previously published mangrove core microbiome^24^ to assess taxonomic overlap.

### Generalized dissimilarity modeling and connectivity analyses

Generalized dissimilarity models (GDMs) were used to quantify nonlinear relationships between microbial community turnover, geographic separation and ecological predictors across Malaysian coastal habitats^25,26^ using the gdm package^27^. Presence-absence community matrices were generated by converting all nonzero ASV abundances to presence (1) and zero abundances to absence (0). Pairwise community dissimilarity was calculated using binary Bray-Curtis dissimilarity via the vegdist() function in the vegan package. Habitat identity, east-west coast identity, and protected-area status were incorporated as categorical predictors by encoding each variable as binary dummy variables at the sample level prior to site-pair formatting.

We first fit a GDM using straight-line geographic distance alone to quantify spatial turnover. A second model incorporated straight-line geographic distance together with habitat identity, east-west coast identity, and protected-area status. Model performance was evaluated using percent deviance explained. Predictor importance was assessed using permutation-based variable importance analyses (gdm.varImp) with 100 permutations. Predictors with spline coefficients equal to zero were removed automatically during model fitting. Spline functions generated by the GDM were used to visualize nonlinear turnover relationships across predictor gradients.

To evaluate whether marine connectivity better explained microbial turnover than straight-line geographic separation, we compared straight-line geographic distance and ocean-connected distance using multiple regression on distance matrices (MRM) implemented in the ecodist package^28^. Straight-line geographic distances were calculated as great-circle (Haversine) distances in kilometers, while ocean-connected distances were calculated using least-cost marine pathways. Multiple regression on distance matrices (MRM) models were fit separately for each distance measure and with both predictors included, using presence-absence community dissimilarity as the response. Significance was assessed using 999 permutations. We additionally visualized the relationship between community dissimilarity and ocean-connected distance across sample pairs using a LOESS-smoothed curve with a 95% confidence interval.

### Environmental vector fitting

To evaluate associations between microbial community turnover and broad-scale marine environmental gradients, environmental variables were extracted from Bio-ORACLE v2.2 surface marine layers at 5 arcmin spatial resolution (approximately 9.2 km at the equator) using the sdmpredictors package^29,30^. Variables were selected a priori to represent oceanographic, productivity, nutrient, and water-chemistry gradients, including mean and range of sea surface temperature, salinity, and chlorophyll concentration, and mean nitrate, phosphate, dissolved oxygen, pH, and photosynthetically available radiation (PAR). Environmental values were extracted at each sampling coordinate. Because several nearshore sampling coordinates overlapped terrestrial or missing raster cells, unavailable environmental values were replaced with values from nearby valid marine raster cells within a 0.2° search radius. Associations between environmental gradients and microbial community composition were assessed by fitting environmental vectors onto unweighted UniFrac NMDS ordinations using the envfit() function in vegan with 999 permutations.

### Comparison of habitat and regional coast effects

To compare the relative influence of habitat identity and regional east-west coast identity on microbial community composition, pairwise unweighted UniFrac distances were calculated among all samples. Pairwise comparisons were classified into four categories based on whether sample pairs shared habitat identity, east-west coast identity, both, or neither. To avoid inflation of similarity arising from samples collected within the same site, analyses excluded within-site comparisons. Mean pairwise dissimilarities were then compared among categories. A contrast analysis was performed between sample pairs that shared coast identity but differed in habitat and sample pairs that shared habitat identity but occurred on opposite coasts. Differences between these groups were evaluated using multiple regression on distance matrices (MRM) implemented in the ecodist package, with coast identity and habitat identity included as binary predictors of community dissimilarity, as the primary inferential test. Because pairwise community dissimilarities are non-independent, multiple regression on distance matrices (MRM) was used to evaluate associations with habitat and coastline identity using permutation-based inference. The MRM included all sample pairs, whereas descriptive comparisons excluded within-site pairs to reduce the influence of local replication. Analyses were also repeated after aggregating replicate communities within sampling sites.

## Results

### Sequencing depth and dataset characteristics

A total of 110 environmental samples were collected. After quality filtering, chimera removal, and taxonomic cleaning, 3 samples contained zero retained bacterial reads and were excluded, leaving 107 samples with retained bacterial sequences and 1,795 ASVs. An additional 33 samples with fewer than 500 retained bacterial reads were excluded because of insufficient sequencing depth, resulting in a final analytical dataset of 74 environmental samples (Fig. S1; Table S1). Retained samples had a median sequencing depth of 3,317 reads per sample (range: 525-17,059 reads), with shallower median sequencing depth on the east coast than the west coast (2,331 versus 3,950 reads). Negative controls contained zero retained bacterial reads after processing (Table S1). The mean retained ASV length was approximately 1,440 bp, and rarefaction curves generally approached asymptotes across both coasts (Fig. S1), indicating that the retained samples provided adequate sequencing depth for downstream community analyses.

### Alpha diversity is conserved across habitats and coastlines

Alpha diversity did not differ significantly by geographic region, habitat, or their interaction after accounting for site identity as a random effect (Fig. S2; Table S2). Observed ASV richness showed no effect of east-west region, habitat, or their interaction (all p > 0.23; Fig. S2A; Table S2). Similarly, Shannon diversity showed no significant effect of coast (p = 0.199), habitat (p = 0.715), or their interaction (p = 0.199; Fig. S2B; Table S2). Site-level random intercepts accounted for 79.6% and 80.6% of the site-plus-residual variance in observed richness and Shannon diversity, respectively, indicating substantial variation among sampling sites after accounting for the fixed effects of habitat and coastline (Table S2). Overall, alpha diversity was largely conserved across habitats and coastlines (Fig. S2; Table S2).

### Regional biogeography is the primary driver of community turnover, with additive habitat effects

Microbial community composition exhibited significant ecological and geographic structure across Peninsular Malaysia (Fig. 1; Table S3). Sample-level PERMANOVA models incorporating sequencing depth and site identity explained 73.3% of variation in unweighted UniFrac dissimilarity (p = 0.001). Models incorporating sequencing depth and either coastline or habitat identity explained 15.3% and 18.3% of variation, respectively (both p = 0.001). At the site level, PERMANOVA using Bray-Curtis dissimilarity of site-averaged relative-abundance profiles identified a significant coastline association (R² = 0.107, p = 0.001), whereas habitat identity was not significant when evaluated alone (R² = 0.114, p = 0.396). The combined coastline and habitat model explained 21.9% of site-level variation (p = 0.007; Table S3). These findings indicate consistent regional structuring, with additional habitat-associated structure evident in the sample-level and combined site-level analyses. NMDS ordinations revealed structuring by both habitat and coast (Fig. 1). Coral communities formed relatively compact compositional groupings, whereas mangrove communities were broader and more heterogeneous, with seagrass communities showing intermediate dispersion (Fig. 1A). East and west coast communities separated clearly in ordination space (Fig. 1B), while some habitat-associated structure remained evident within each coast, particularly on the east coast (Fig. 1C). Geographic vector fitting identified significant associations between community composition and longitude (R² = 0.307, p = 0.001) and latitude (R² = 0.105, p = 0.016; Table S3).

**Figure 1.**
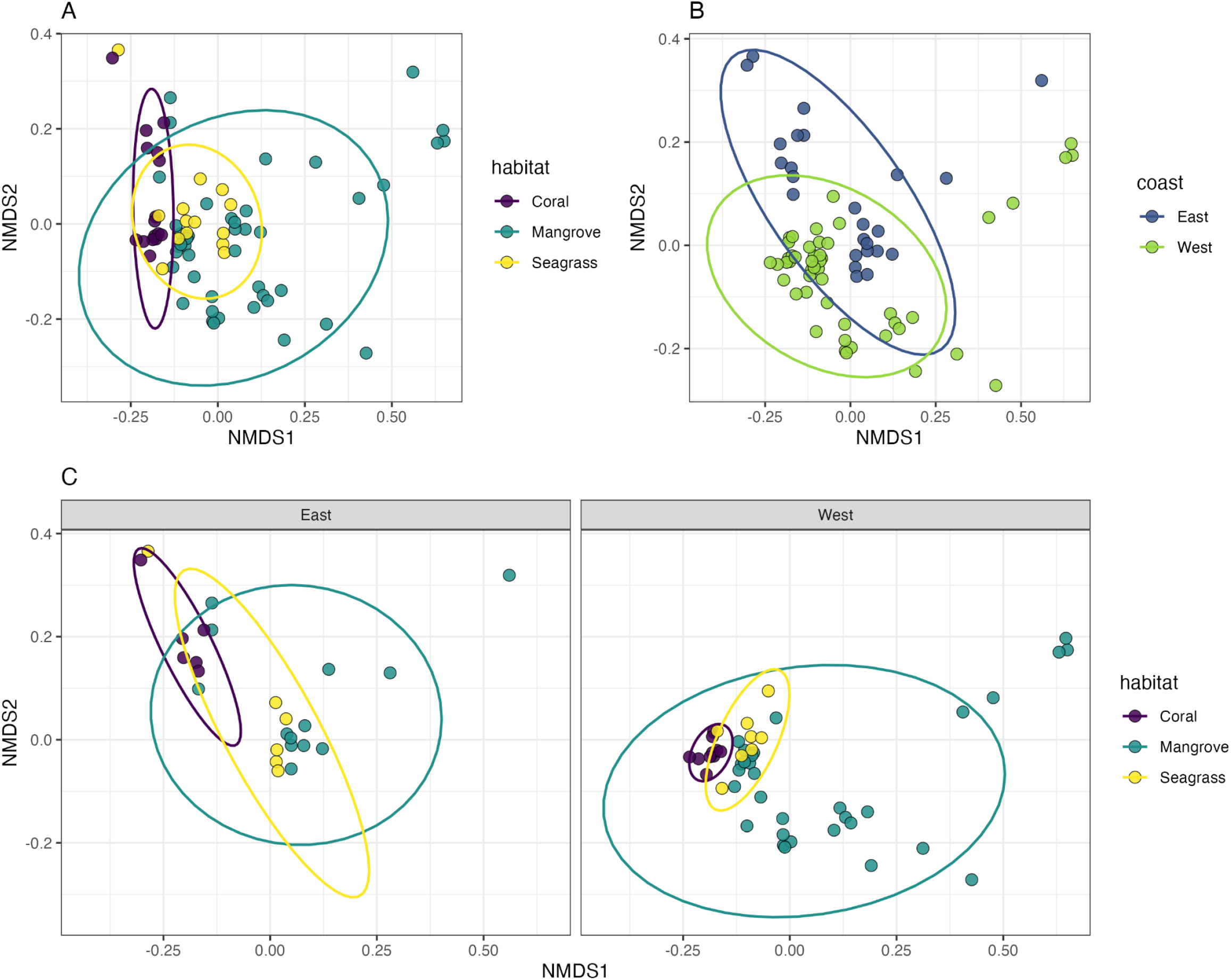
NMDS ordinations reveal habitat and geographic structuring of Malaysian marine microbial communities. Non-metric multidimensional scaling (NMDS) ordinations based on unweighted UniFrac dissimilarities among Malaysian marine microbial communities. Points represent individual samples and ellipses represent 95% confidence intervals around group centroids. **A.** Samples colored by habitat type (coral, mangrove, seagrass) across all sites. **B.** Samples colored by geographic region (east and west coasts). **C.** Habitat-specific community structure shown separately for east and west coast samples.

Dispersion analyses found no significant difference in multivariate dispersion between east and west coast communities (betadisper, F = 0.00006, p = 0.989; Table S3), suggesting that coast-associated community differences were not driven primarily by differences in within-group dispersion. In contrast, multivariate dispersion differed significantly among habitats (F = 11.55, p = 0.002) and between protected and unprotected sampling locations (F = 8.22, p = 0.007; Table S3). Habitat-associated differences in community composition should therefore be interpreted cautiously.

To distinguish the influence of regional biogeography from habitat identity, we compared community similarity among samples sharing habitat versus coastline identity. MRM analyses identified coast identity as a significant predictor of community dissimilarity (coefficient = 0.066, p = 0.001), whereas habitat identity was not significant after accounting for this structure (coefficient = 0.012, p = 0.341; Table S4A). Consistent with this, communities from different habitats on the same coast were more similar to one another than communities from the same habitat on opposite coasts (mean unweighted UniFrac distance = 0.694 versus 0.750; Fig. S4; Table S4A). Communities differing in both habitat and east-west coast identity were the most dissimilar (mean distance = 0.755), whereas communities sharing both habitat and coastline had a mean distance of 0.738 after within-site comparisons were excluded (Fig. S4; Table S4A). The same pattern was observed in site-level comparisons: communities from different habitats on the same coast were more similar to one another than communities from the same habitat on opposite coasts (mean distance = 0.667 versus 0.753; Table S4B). Together, these patterns support a stronger association between regional coastline identity and community dissimilarity than between habitat identity and community dissimilarity in the models examined (Fig. S4; Table S4A,B).

We next examined whether the overall community patterns suggested a closer compositional relationship among particular habitat types. Seagrass communities were compositionally intermediate between coral and mangrove communities. The unweighted UniFrac distance between coral and mangrove centroids (0.373) exceeded the distance between seagrass and either coral (0.308) or mangrove (0.245; Table S4C). Mean Sørensen dissimilarity and turnover were highest for coral-mangrove and mangrove-seagrass comparisons, whereas coral-seagrass communities showed lower mean dissimilarity and turnover (Table S4D). However, these habitat differences were not significant when sampling sites were treated as the independent units of replication. To further examine the extent of taxonomic overlap among habitats, we compared the habitat-specific core microbiomes. The seagrass core microbiome contained 13 of 54 coral core ASVs (24%) and eight of nine mangrove core ASVs (89%), further supporting compositional overlap between seagrass and mangrove habitats in particular (Table S4E).

### Ocean-connected distance better explains bacterial community turnover

Community dissimilarity increased significantly with ocean-connected distance across all samples for both unweighted (Mantel r = 0.204, p = 0.001) and weighted UniFrac (r = 0.192, p = 0.001; Fig. 2B; Table S5). Significant distance-decay relationships were also detected within each habitat for both unweighted and weighted UniFrac distances (all p ≤ 0.006; Fig. 2C; Table S5). The strongest distance-decay relationships occurred within seagrass communities (unweighted: r = 0.760; weighted: r = 0.663), but these relationships should be interpreted cautiously because the seagrass analysis included fewer samples than the coral and mangrove comparisons, and east coast seagrass representation was limited to a single site after depth filtering (Fig. 2C; Table S5). Together, these results show that microbial turnover increased with ocean-connected spatial separation across Peninsular Malaysia (Fig. 2B,C; Table S5), and suggests that ocean-connected distances provide a more biologically meaningful representation of spatial separation than straight-line distances in this coastal system.

**Figure 2.**
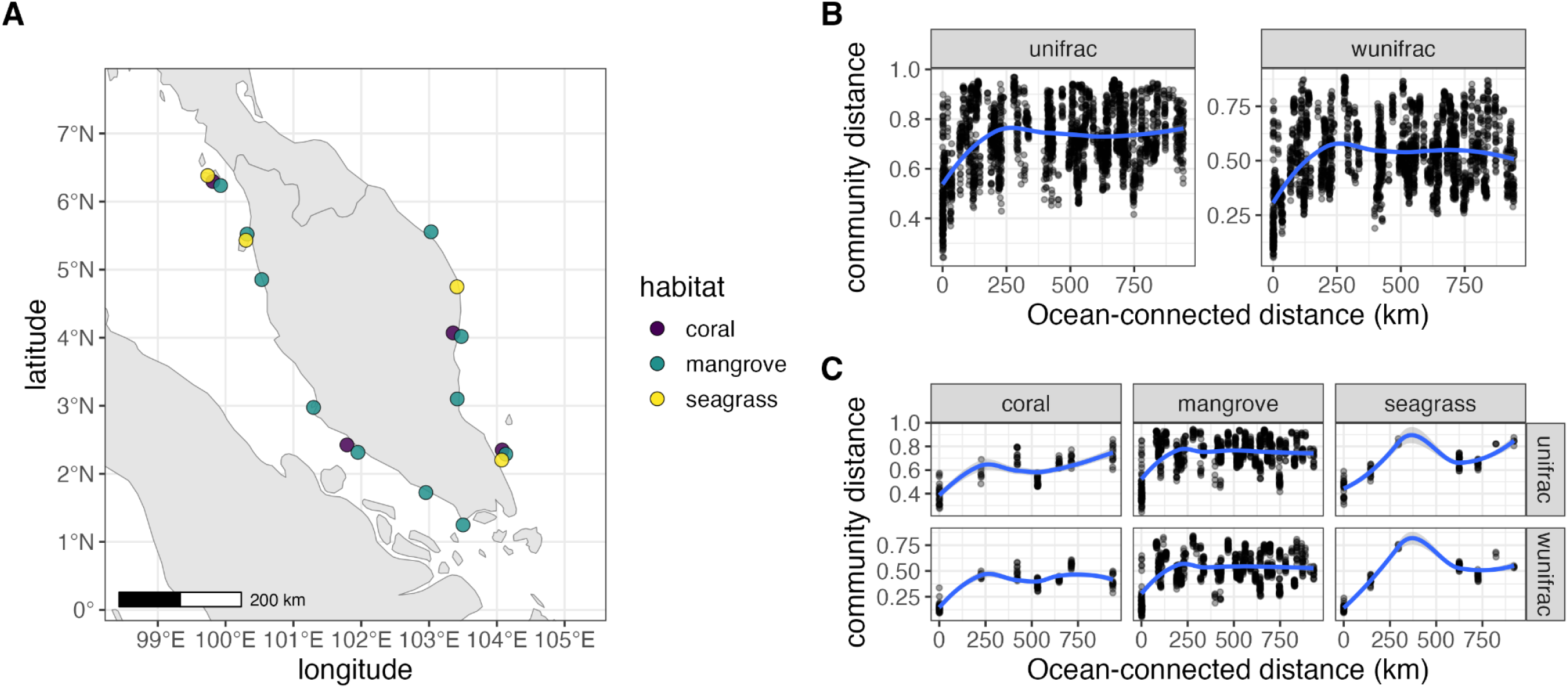
Spatial structure and distance-decay relationships across Malaysian marine microbial communities. **A.** Approximate sampling sites across Peninsular Malaysia colored by habitat type (coral, mangrove, and seagrass). One representative recorded coordinate is shown per sampling site, and points were slightly jittered for visualization where sites were closely clustered; original sample coordinates were retained for all spatial analyses and are provided in Table S1. **B.** Pairwise community dissimilarity as a function of ocean-connected distance across all samples for weighted and unweighted UniFrac distances. Lines represent LOESS-smoothed trends with 95% confidence intervals. **C.** Habitat-specific distance-decay relationships showing pairwise community dissimilarity as a function of ocean-connected distance within coral, mangrove, and seagrass habitats for weighted and unweighted UniFrac distances. Lines represent LOESS-smoothed trends with 95% confidence intervals.

### Distinct bacterial taxa distinguish habitats and coastlines

Differential abundance analyses identified bacterial taxa associated with habitat and east-west coast identity (Fig. 3; Table S8A,B). Coral communities had the largest number of habitat-associated taxa, including members of Flavobacteriaceae, Crocinitomicaceae, Planctomycetota, and the OM60(NOR5) clade. Synechococcus CC9902 was particularly abundant in coral communities, although it was also abundant in seagrass samples. Seagrass communities had higher mean abundances of Roseovarius, Pirellula, Cryomorphaceae-associated taxa, and Cyanobium PCC-6307, although Cyanobium showed similar mean abundances in coral and seagrass samples. Marinobacterium was most abundant in mangrove communities. Coast-associated taxa also differed between regions, with Fluviicola, the NS9 marine group, and CL500-3 associated with the east coast, and Ferrovum, Candidatus Actinomarina, the NS5 marine group, OM182, and AEGEAN-169 associated with the west coast (Fig. 3B; Table S8B).

**Figure 3.**
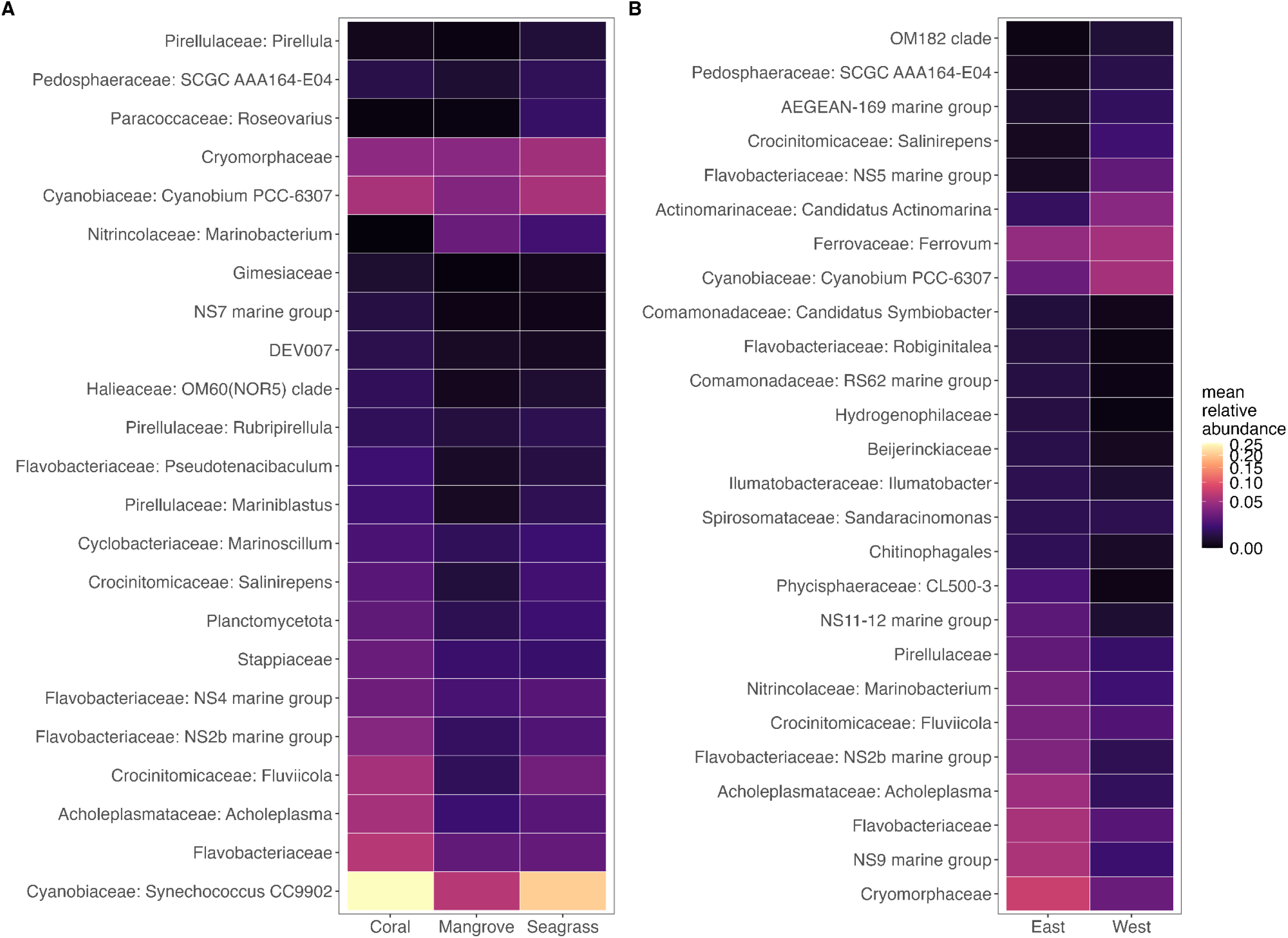
Differentially abundant bacterial genera associated with habitat type and east-west coast identity. Genera were identified using corncob differential abundance models, and heatmap color intensity represents mean relative abundance within each group. **A.** Habitat-associated genera across coral, mangrove, and seagrass samples. **B.** Coast-associated genera across east and west coast samples.

Because replicate samples were nested within sites, we repeated the differential abundance analyses using sampling sites as the units of analysis. This site-level sensitivity analysis identified fewer significant taxa, indicating that taxon-level associations were sensitive to the unit of replication (Table S8C). Five taxa remained significant in the habitat-only model, one remained significant in the coast-only model, and 15 remained significant in the combined habitat-plus-coast model. Thus, the strongest taxonomic associations were more reproducible across sites than the full set of sample-level associations, and individual sample-level results should be interpreted as exploratory.

### Generalized dissimilarity modeling reveals hierarchical spatial structuring of microbial turnover

To further evaluate the relative contributions of geographic separation and habitat-associated predictors to microbial turnover, we used generalized dissimilarity modeling (GDM), which supported a strong role for geographic separation in structuring microbial turnover. A model including only straight-line geographic distance explained 27.9% of deviance in presence-absence community composition, while adding habitat identity, east-west coast identity, and protected-area status increased explained deviance to 29.5% (Fig. 4A; Table S6A). Straight-line geographic distance was the dominant predictor of compositional turnover (importance = 64.5, p < 0.01), followed by mangrove habitat identity (importance = 3.7, p = 0.01), whereas east-west coast identity was not significant after accounting for geographic distance (importance = 1.8, p = 0.10; Fig. 4A; Table S6B).

**Figure 4.**
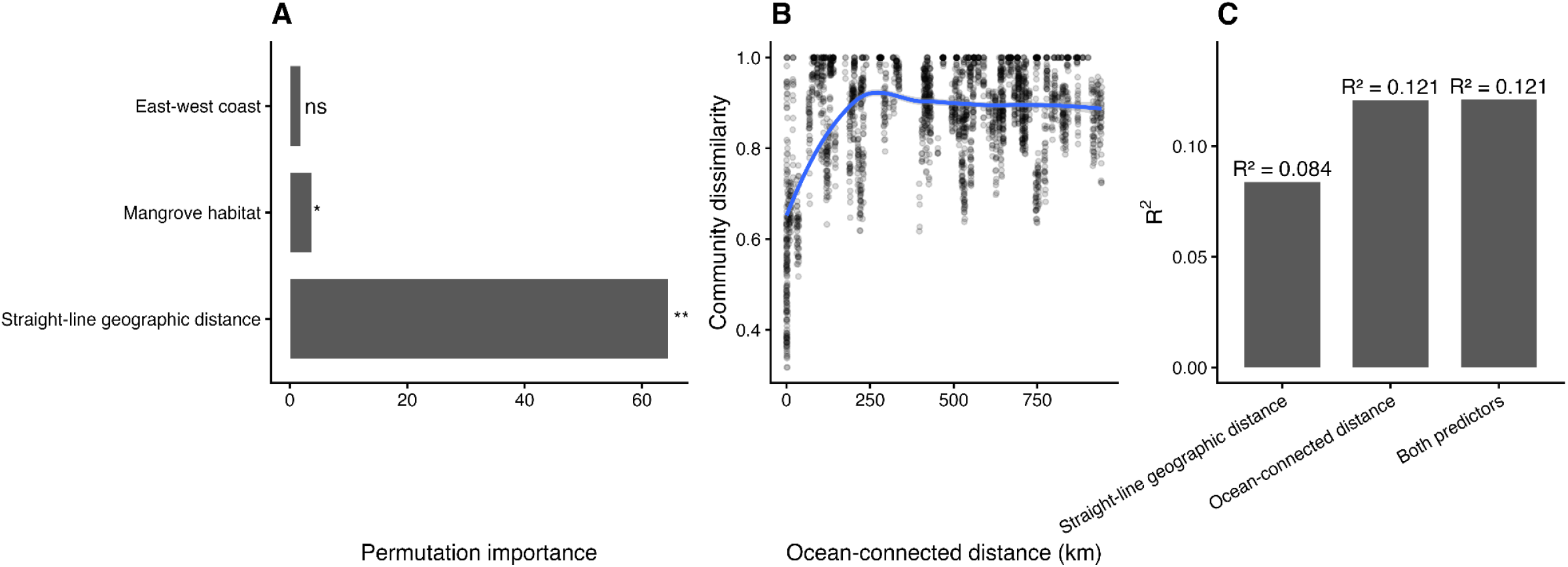
Spatial predictors of microbial community turnover across Peninsular Malaysia. **A.** Permutation-based predictor importance from a generalized dissimilarity model (GDM) of presence-absence community composition incorporating straight-line geographic distance, coast, habitat, and protected-area status. Asterisks indicate permutation-based significance (*p < 0.05, **p < 0.01, ***p < 0.001; ns, not significant). **B.** Presence-absence community dissimilarity as a function of ocean-connected distance across sample pairs. The line represents a LOESS-smoothed trend with a 95% confidence interval. **C.** Variance explained (R^2^) by multiple regression on distance matrices (MRM) models containing straight-line geographic distance, ocean-connected distance, or both distance predictors.

Ocean-connected distance showed a nonlinear relationship with microbial community turnover, with presence-absence dissimilarity increasing most strongly over approximately the first 200-250 km before reaching a broad plateau (Fig. 4B). In separate MRM models, ocean-connected distance explained 12.1% of variation in community dissimilarity compared with 8.4% for straight-line geographic distance (both p = 0.001; Fig. 4C; Table S6C). A model containing both distance measures explained approximately the same proportion of variation as the ocean-connected distance model alone (12.1%; Fig. 4C; Table S6C). Together, these results indicate that ocean-connected distance better captures spatial structure among coastal microbial communities than straight-line geographic distance (Fig. 4; Table S6).

Collectively, the spatial analyses revealed broad regional patterns of turnover associated with geographic separation and ocean-connected distance, with additional differentiation associated with habitat identity (Figs. 2,4; Table S6).

### Regional environmental gradients parallel bacterial community structure

We next examined whether broad-scale environmental gradients were associated with the observed regional differences in community composition. Bio-ORACLE environmental conditions differed substantially between east and west coast sites (Fig. S3). In contrast, coral, mangrove, and seagrass habitats showed considerable overlap within coastlines, suggesting that regional environmental differences exceeded habitat-level environmental differences (Fig. S3). East coast sites were generally associated with higher salinity, greater temperature variability, and higher dissolved oxygen concentrations, whereas west coast sites were associated with warmer and more nitrate- and chlorophyll-rich conditions (Fig. S3). Environmental vector fitting identified several significant associations between marine environmental gradients and microbial community composition (Fig. 5; Table S7). The strongest fitted variables included mean sea surface temperature (R² = 0.371, p = 0.001), sea surface temperature range (R² = 0.342, p = 0.001), photosynthetically available radiation (R² = 0.267, p = 0.001), and mean dissolved oxygen concentration (R² = 0.192, p = 0.001; Fig. 5; Table S7). Mean phosphate concentration (R² = 0.203, p = 0.002), salinity range (R² = 0.201, p = 0.002), and mean chlorophyll concentration (R² = 0.165, p = 0.005) were also significantly associated with community composition, and all 11 environmental variables were significant at p ≤ 0.05 (Fig. 5; Table S7).

**Figure 5.**
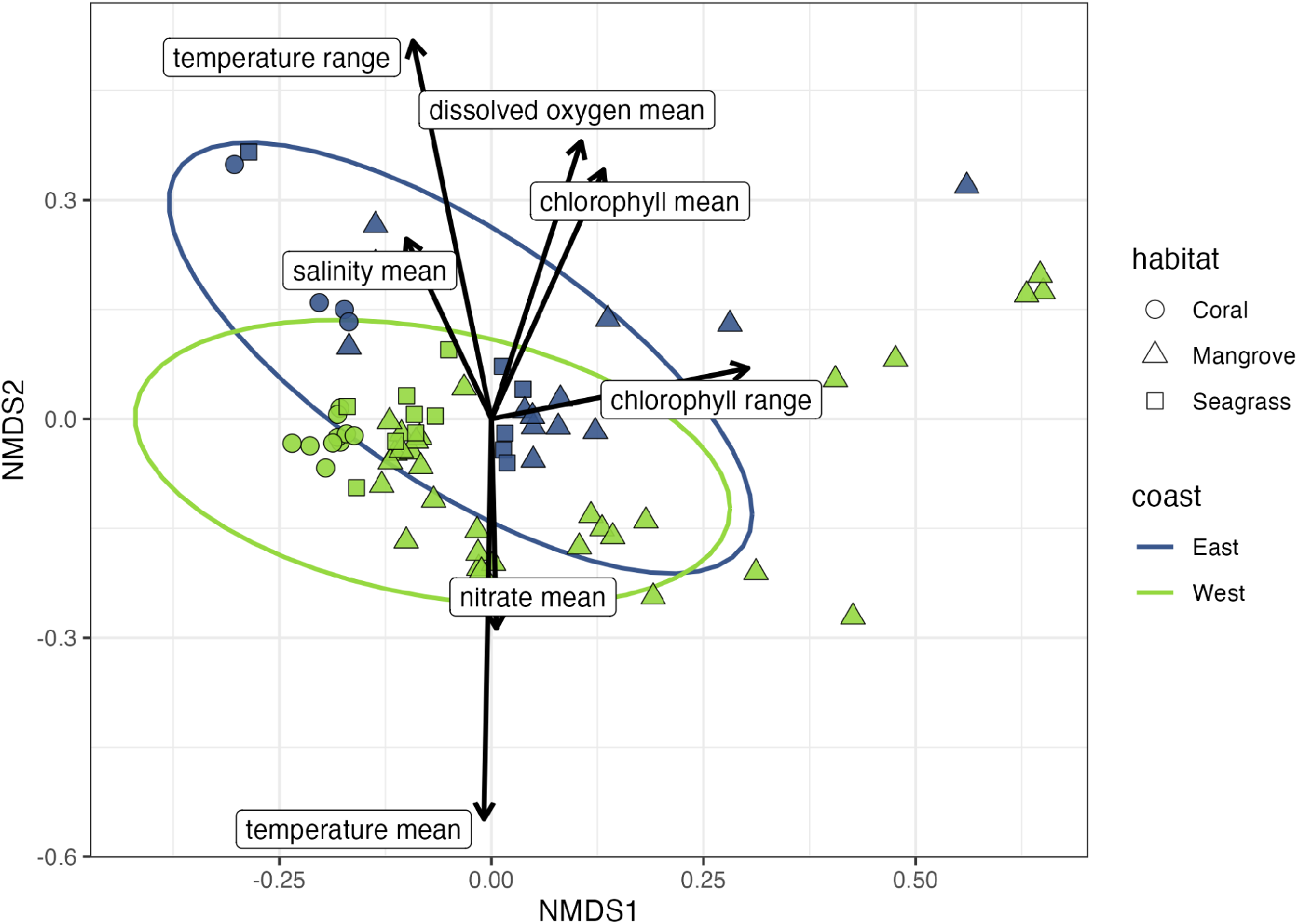
Environmental gradients associated with microbial community structure across Peninsular Malaysia. NMDS ordination of microbial communities based on unweighted UniFrac distances. Points represent individual samples, with color indicating coast and shape indicating habitat. Ellipses represent 95% confidence regions for east and west coast samples. Arrows show significant (p ≤ 0.05) Bio-ORACLE environmental variables fitted to the ordination using envfit; arrow direction indicates the direction of increasing values and arrow length reflects the strength of the association with community composition.

## Discussion

Coastal bacterial communities across Peninsular Malaysia exhibited structuring associated with both regional biogeography and local habitat identity. Coastline identity was a stronger predictor than habitat identity in the MRM analysis, with communities from different habitats on the same coastline generally more similar than those from the same habitat on opposite coastlines. Site-level analyses supported regional differentiation, while habitat-associated patterns were more variable across approaches. Together, these findings are consistent with local habitat-associated communities occurring within broader regional microbial assemblages.

Environmental analyses showed that regional oceanographic differences were strongly associated with east-west microbial turnover. West coast sites were warmer and more nitrate- and chlorophyll-rich, whereas east coast sites had higher salinity, greater thermal variability, and higher dissolved oxygen. These gradients are consistent with known ecological differences between the eastern coastline and the Strait of Malacca^31,32^, where turbidity, terrestrial runoff, nutrient inputs, and coastal development may contribute to elevated chlorophyll and nutrient concentrations^33–35^.

Regional east-west coast identity was the primary predictor of microbial dissimilarity, outweighing the independent effect of habitat identity and suggesting that coral reef, mangrove, and seagrass seawater communities are primarily assembled from regional species pools that differ between coastlines. Bacterial communities occupying different habitats on the same coastline were more similar than those occupying the same habitat on opposite coastlines at both the sample and site level. Although habitat identity was not significant in the MRM after accounting for coastline, the combined coast and habitat model explained more site-level variation than the coast-only model, consistent with additional habitat-associated structuring that does not independently establish a significant habitat effect. The regional pool of taxa associated with each coastline may vary with large-scale oceanographic conditions and historical connectivity, constraining the communities available for local habitat filtering. Similar interactions between regional species pools and habitat filtering have been documented in macroecological systems^36–38^ but are less frequently evaluated in marine microbial communities.

Spatial patterns support an important role for regional marine connectivity in structuring Malaysian coastal microbiomes. The stronger relationship of microbial turnover with ocean-connected rather than straight-line distance is consistent with the expectation that marine microbial connectivity is better represented by water-connected pathways than by distances that cross terrestrial barriers^11,12,39^. These shortest-path distances account for coastline geometry but do not incorporate ocean circulation and therefore cannot independently establish dispersal limitation or quantify microbial exchange between coastlines. The strongest distance-decay relationship was observed within seagrass habitats, although seagrass analyses were based on fewer sites than coral and mangrove habitats and therefore the magnitude of this relationship should be interpreted cautiously. Although distance-decay relationships were weaker across the full dataset, GDM similarly identified geographic separation as the single strongest predictor of microbial turnover. Together, these results suggest that geographic separation and regional marine connectivity contribute meaningfully to microbial biogeography across Malaysian coastal ecosystems.

Habitat-associated bacterial taxa were broadly consistent with known ecological differences among coral reefs, seagrass meadows, and mangroves. Coral-associated communities included multiple Flavobacteriaceae and Crocinitomicaceae lineages, consistent with the importance of Flavobacteria in the degradation and recycling of complex organic matter in aquatic environments^40–43^. Cyanobacterial lineages were abundant in both coral and seagrass communities, with *Synechococcus* CC9902 most abundant in coral samples and *Cyanobium* PCC-6307 exhibiting similar mean abundances in coral and seagrass samples. Seagrass communities showed higher mean abundances of taxa including *Roseovarius* and *Pirellula* in the sample-level analysis, consistent with potential habitat-associated differences in water-column bacterial assemblages^7,44^. These taxon-level associations were less consistently supported in the site-level sensitivity analysis. Mangrove communities were primarily distinguished by *Marinobacterium*, a genus associated with coastal and mangrove sediments and potentially involved in nitrogen cycling^45^. Together, these patterns suggest that microbial differentiation across Peninsular Malaysia reflects both local habitat conditions and broader regional environmental context.

The intermediate composition of seagrass communities is consistent with the spatial arrangement of these coastal habitats, where seagrass meadows commonly occur between nearshore mangroves and more offshore coral reefs. Seagrass communities showed greater phylogenetic similarity to both mangrove and coral communities than coral and mangrove communities showed to one another, while the Sørensen decomposition showed lower descriptive dissimilarity between coral and seagrass than between coral and mangrove or mangrove and seagrass. These patterns suggest that seagrass microbial communities share compositional features with both neighboring ecosystems, although habitat-pair Sørensen differences were not significant at the site level. This overlap may reflect shared environmental conditions, exchange among adjacent habitats, or both.

Comparison with a previously reported mangrove core microbiome revealed surprisingly limited overlap between host-associated mangrove taxa and the genera identified as differentially abundant in the present study. Only four genera identified as differentially abundant in the present study overlapped with the published mangrove core microbiome^24^, and two of these (*Marinobacterium* and *Pirellula*) were significantly associated with habitat identity in the present dataset (Table S9). Both genera were detected in sediments and pneumatophores associated with both *Avicennia alba* and *Sonneratia alba* in the published dataset^24^, suggesting that they may represent broadly distributed mangrove-associated bacteria rather than microorganisms restricted to a single host structure (Table S9). More generally, the limited overlap between studies suggests that host-associated mangrove microbiomes and surrounding seawater communities represent partially distinct ecological assemblages despite occupying the same broad coastal environments.

Several limitations should be considered when interpreting these findings. First, seawater samples capture free-living and particle-associated communities rather than the full diversity of habitat-associated microbiomes in tissues or sediments. Second, Bio-ORACLE environmental data have relatively coarse spatial resolution and may not capture fine-scale habitat variation. Third, protected-area status was strongly confounded with site identity, limiting inference about management effects. Finally, shallower sequencing depth on the east coast resulted in unequal retained sample sizes (25 east, 49 west) and reduced representation of east coast coral and seagrass sites. Although sequencing depth was accounted for in PERMANOVA models and rarefaction curves indicated adequate sampling, this imbalance limits the precision of habitat-specific comparisons, particularly the seagrass distance-decay result. More broadly, observational data cannot fully disentangle the processes underlying the observed patterns of community turnover.

Despite these limitations, our results reveal a hierarchical structure underlying Malaysian coastal microbiomes. Regional biogeography emerged as a consistent correlate of community composition, while habitat-associated differences contributed additional structure within regional assemblages. Environmental gradients, marine connectivity, and geographic separation further contributed to microbial turnover, emphasizing the importance of considering both regional and habitat-level processes in tropical coastal microbiomes.

## Data availability statement

Raw sequence data have been deposited in the NCBI Sequence Read Archive under BioProject PRJNA1516003. Sample metadata and reproducible analysis scripts are available through GitHub (https://github.com/talia-backman/malaysia_16s) and are permanently archived on Zenodo^46^.

## Ethics statement

Not applicable. This study involved environmental seawater samples and did not involve human participants or experimental animals.

## Author Contributions

Talia Backman: Bioinformatics, formal analysis, visualization, writing-original draft. Ying Giat Seah: Investigation, data curation, writing-review. Jen Nie Lee: Investigation, data curation, writing-review. Geoffrey Zahn: Conceptualization, writing-original draft, writing-review and editing. Benjamin J. Wainwright: Conceptualization, investigation, data curation, writing-original draft, writing-review and editing, supervision, funding acquisition. All authors reviewed and approved the final manuscript.

## Acknowledgments

OpenAI model GPT 5.5 was used during manuscript preparation to assist with organization of code and manuscript materials. All scientific analyses, interpretations, and final manuscript content were produced by the authors. The authors acknowledge William & Mary Research Computing for providing computational resources and/or technical support that have contributed to the results reported within this paper. URL: https://www.wm.edu/it/rc

---

**Figure S1.**
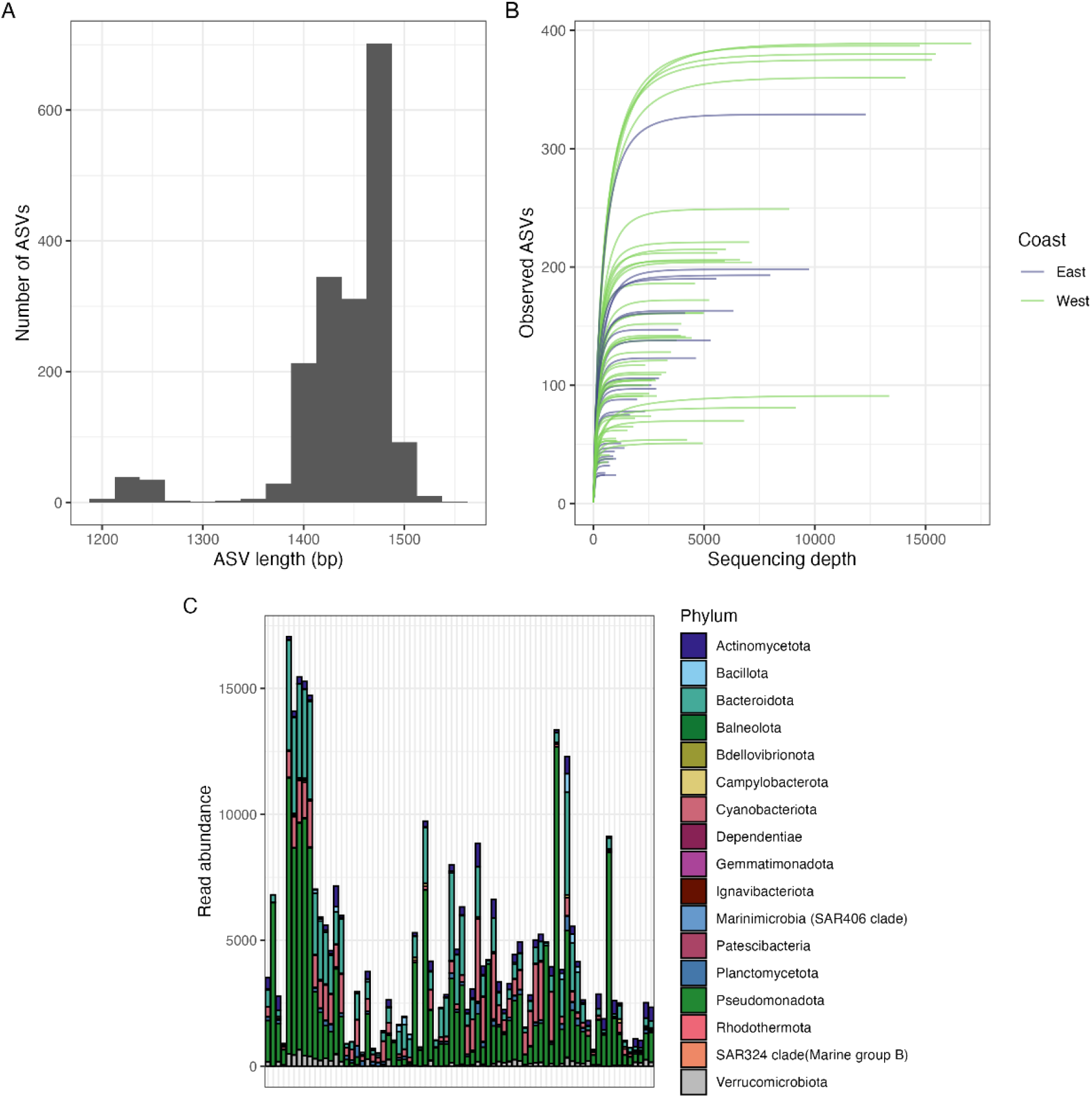
Sequencing characteristics and taxonomic composition of the Malaysian marine 16S dataset. **A.** Length distribution of retained ASVs (n = 1,795) following quality filtering, primer trimming, chimera removal, and taxonomic filtering. **B.** Rarefaction curves showing observed ASV richness as a function of sequencing depth for individual environmental samples, colored by coast (east and west). Curves terminate at each sample’s sequencing depth after filtering to a minimum of 500 reads. **C.** Phylum-level taxonomic composition across retained samples following dataset cleaning and filtering. Bars represent individual samples and colors indicate bacterial phyla.

**Figure S2.**
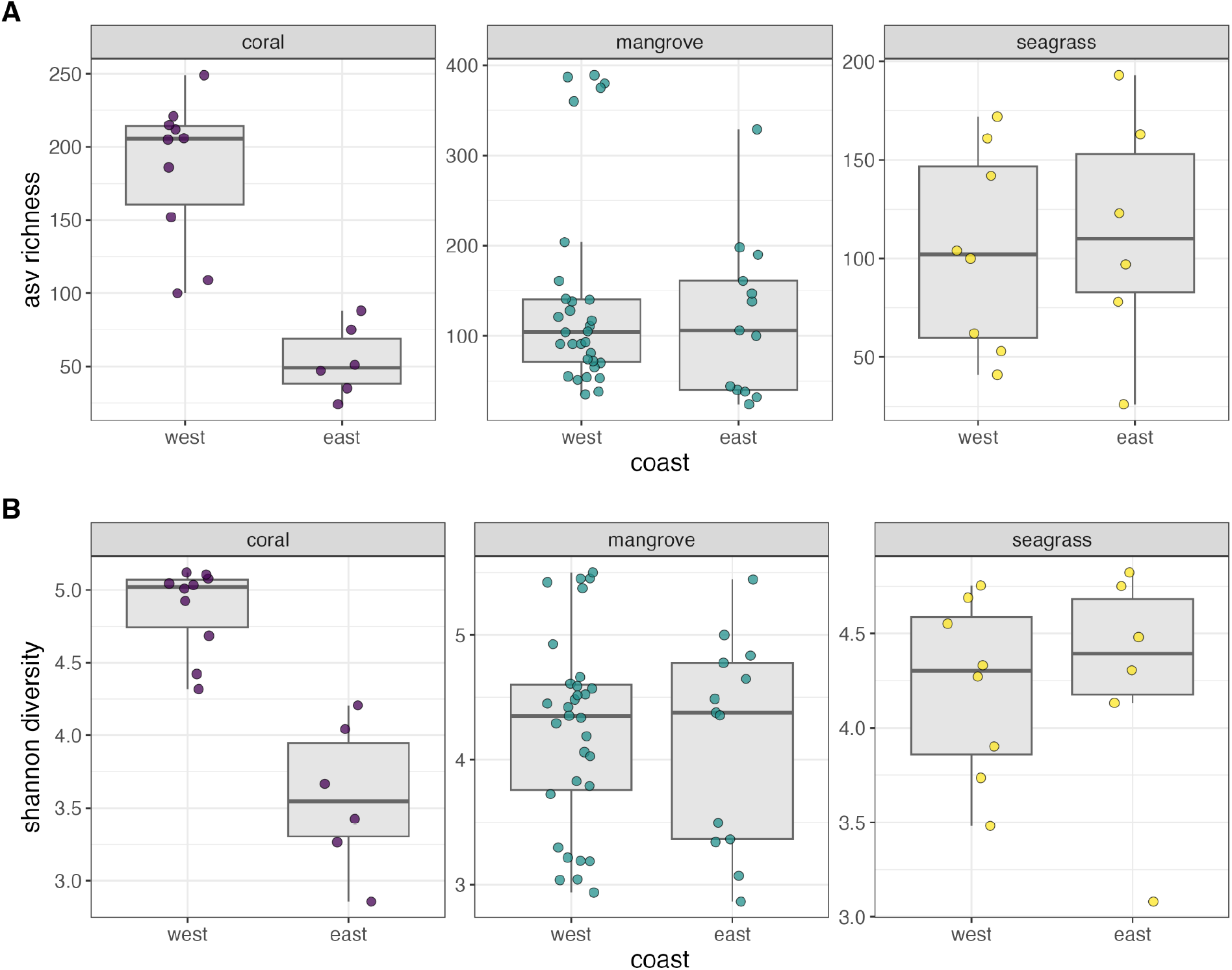
Alpha diversity across Malaysian marine habitats and geographic regions. **A.** Observed ASV richness across coral, mangrove, and seagrass samples from the west and east coasts of Peninsular Malaysia. **B.** Shannon diversity across the same habitat and coast groups. Points represent individual samples and boxplots show the distribution within each group.

**Figure S3.**
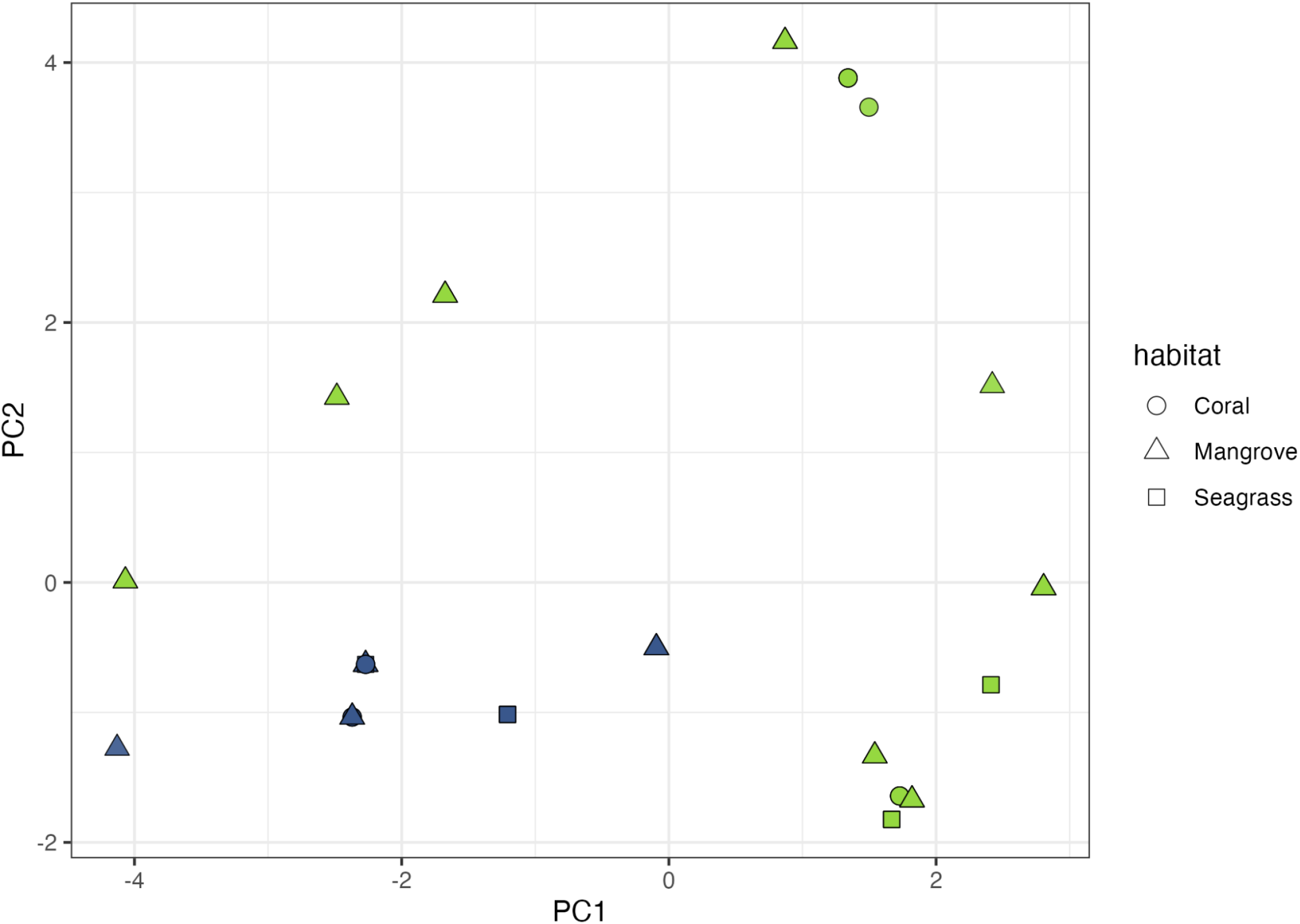
Environmental variation across Malaysian marine sampling sites. Principal component analysis (PCA) of Bio-ORACLE environmental variables extracted for sampling locations. Points represent individual samples, with color indicating coast and shape indicating habitat.

**Figure S4.**
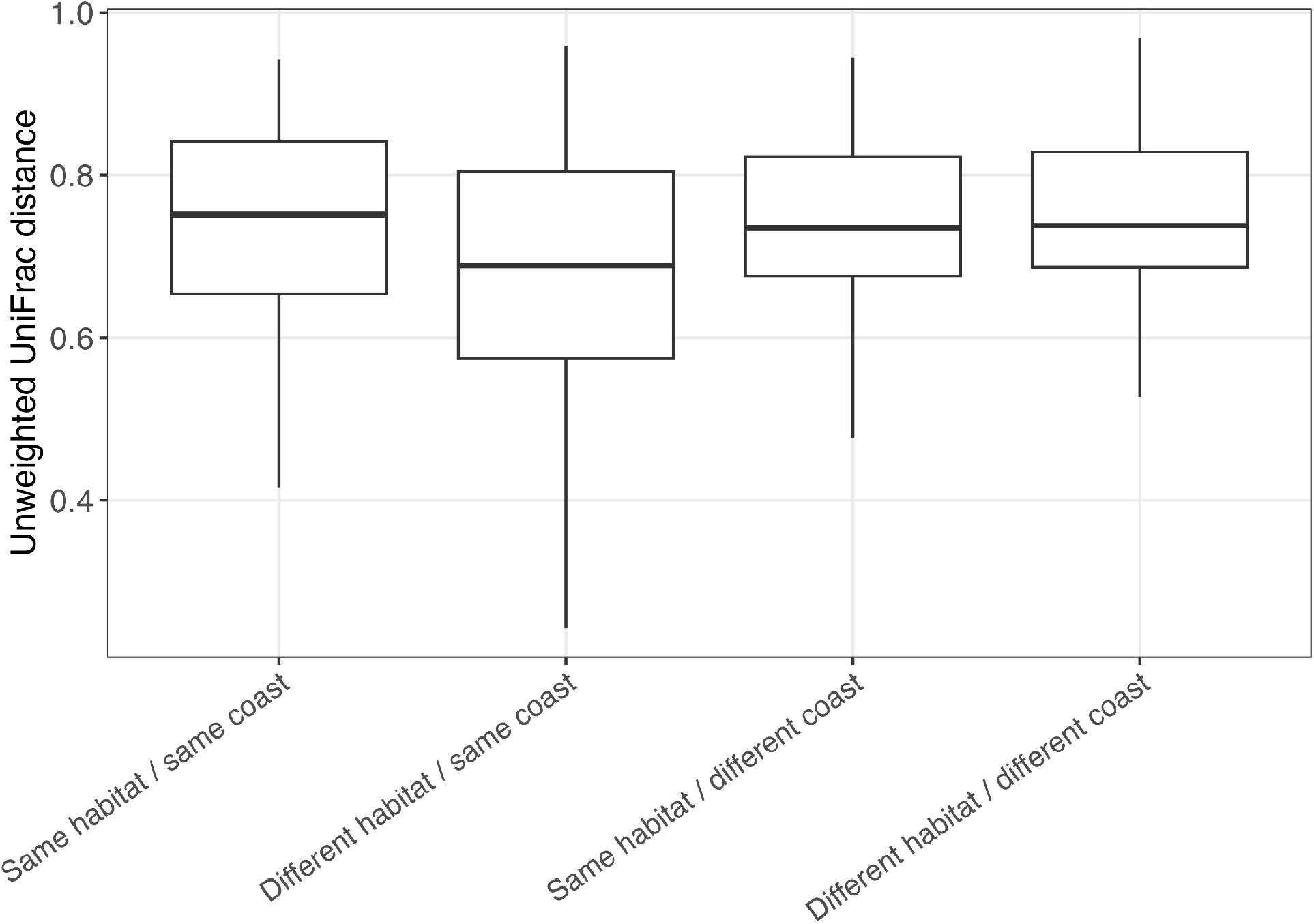
Comparison of habitat identity and east-west coast identity as predictors of microbial community composition. Pairwise unweighted UniFrac distances were calculated between samples and grouped according to whether sample pairs shared habitat identity, coast identity, both, or neither. Within-site comparisons were excluded. Multiple regression on distance matrices (MRM) indicated that coast identity (p = 0.001) but not habitat identity (p = 0.341) was a significant predictor of community dissimilarity after accounting for non-independence of pairwise distances (see Table S4).

